# LRTox: A Label-Relation-Aware Transformer for Interpretable Multi-Label Protein Toxicity Prediction

**DOI:** 10.64898/2026.12.11.773458

**Authors:** Zihao Wang, Haohan Zhang, Zhihong Zhao, Yang Yang, Wenying Yan

## Abstract

**Motivation:** Accurate protein toxicity prediction supports biosafety assessment and bioactive-molecule screening. However, most existing predictors formulate the task as binary or mutually exclusive single-label classification, failing to characterize multi-functional toxins under long-tailed label distributions and inter-label dependencies.

**Results:** We present LRTox, an end-to-end multi-label framework coupling an rsLoRA-adapted ESM2 encoder with a Label-Query Decoder that models inter-label dependencies via self-attention and extracts label-specific sequence evidence via cross-attention. Representation-Space Mixup and a composite binary cross-entropy and soft Jaccard loss jointly regularize learning across imbalanced label sets. On a 5,442-protein Swiss-Prot benchmark (508 test proteins) spanning 11 labels, LRTox achieves a Subset Accuracy of 0.811, Macro-F1 of 0.910, and Micro-F1 of 0.922, outperforming existing predictors while revealing label-association patterns consistent with toxicological evidence.

**Availability and implementation:** Source code and benchmark splits are freely available at https://github.com/SZMIH/LRTox.

**Supplementary information:** Supplementary Table S1 accompanies this preprint.

## 1 Introduction

Toxic proteins, found in animal venoms, plants, and microorganisms, are of considerable significance to public health, biosafety, and drug discovery. Their target specificity and biological activity can also provide useful leads for therapeutic and functional molecule development (Guan *et al*. 2025, Yan *et al*. 2025). Thus, accurately predicting protein toxicity is of substantial practical importance. Given the rapid growth of protein sequence databases, computational methods provide an efficient means of prioritizing candidate sequences before laboratory validation. Early predictors relied mainly on sequence composition, physicochemical descriptors, and conventional machine-learning algorithms (Gupta *et al*. 2013), whereas recent deep-learning methods and pretrained protein language models (PLM) have enabled richer sequence representations (Elnaggar *et al*. 2021, Vishnoi *et al*. 2020).

Existing computational methods for protein toxicity prediction have evolved across different problem formulations and taxonomies. Conventional tools predominantly formulate the task as binary classification, distinguishing between toxic and non-toxic sequences, as in ToxinPred2 (Sharma *et al*. 2022) and ToxinPred 3.0 (Rathore *et al*. 2024). While useful for coarse screening, binary predictors cannot identify specific toxic patterns. For finer characterization, subsequent studies expanded to multi-category classification; e.g., MultiTox classifies proteins into four broad functional groups (Sharma *et al*. 2025), and MultiToxPred predicts 27 toxin classes via an ensemble framework (Beltrán *et al*. 2024). However, these methods typically assume mutually exclusive single-label classification, assigning each protein to only one toxicity category. Other specialized methods, such as NNTox (Jain and Kihara 2019), predict toxicity modes yet rely on Gene Ontology annotations, rather than directly performing end-to-end functional inference from sequence.

Crucially, natural toxic proteins inherently exert multiple coexisting toxicity functions via different biological mechanisms (Bedraoui *et al*. 2024). For example, certain snake venom toxins concurrently target ion channels to disrupt neurotransmission while interfering with hemostatic or cell-adhesion pathways to elicit systemic toxicity (Bittenbinder *et al*. 2024). Nevertheless, neither binary classification nor single-label categorization is capable of fully capturing the multiple toxic functions exerted by individual proteins. Extending protein toxicity prediction to a fine-grained, sequence-based multi-label classification setting is therefore an essential step toward realistic functional annotation (Zhang and Zhou 2014).

However, existing multi-label approaches exhibit several limitations. First, simple local sequence features inadequately capture the contextual dependencies and long-range residue interactions inherent in protein sequences. Second, existing models conventionally treat toxicity labels as independent, thereby failing to characterize the co-occurrence, mutual exclusion, or conditional dependencies among toxicity labels. Third, the empirical distribution of toxicity labels across annotated datasets is typically imbalanced. To systematically address these limitations, we develop LRTox, a framework that enables not only effective simultaneous prediction of protein toxicity labels, but also explicit modeling of potential relationships among distinct toxicity categories. The performance of the framework is evaluated via three-seed experiments, component ablation studies, and benchmark comparisons against external predictive tools. Finally, inter-label relation interpretability analysis is conducted via model-output coupling, label-query attention inspection, and characterization of annotation-level associations.

## 2 Materials and methods

### 2.1 Dataset construction

Protein sequences were retrieved from the Swiss-Prot section of UniProtKB (The UniProt Consortium 2025). Starting from the general toxin keyword KW-0800, we collected sequences annotated with 11 descendant toxicity keywords: KW-0528, KW-1199, KW-1213, KW-0872, KW-0123, KW-1217, KW-1216, KW-1061, KW-0260, KW-0959, and KW-1255. A sequence associated with more than one keyword was retained as a multi-label sample. After sequence deduplication, data cleaning, and multi-label mapping, the final dataset contained 5,442 unique protein sequences, as shown in Fig. 1(a).

**Fig. 1.**
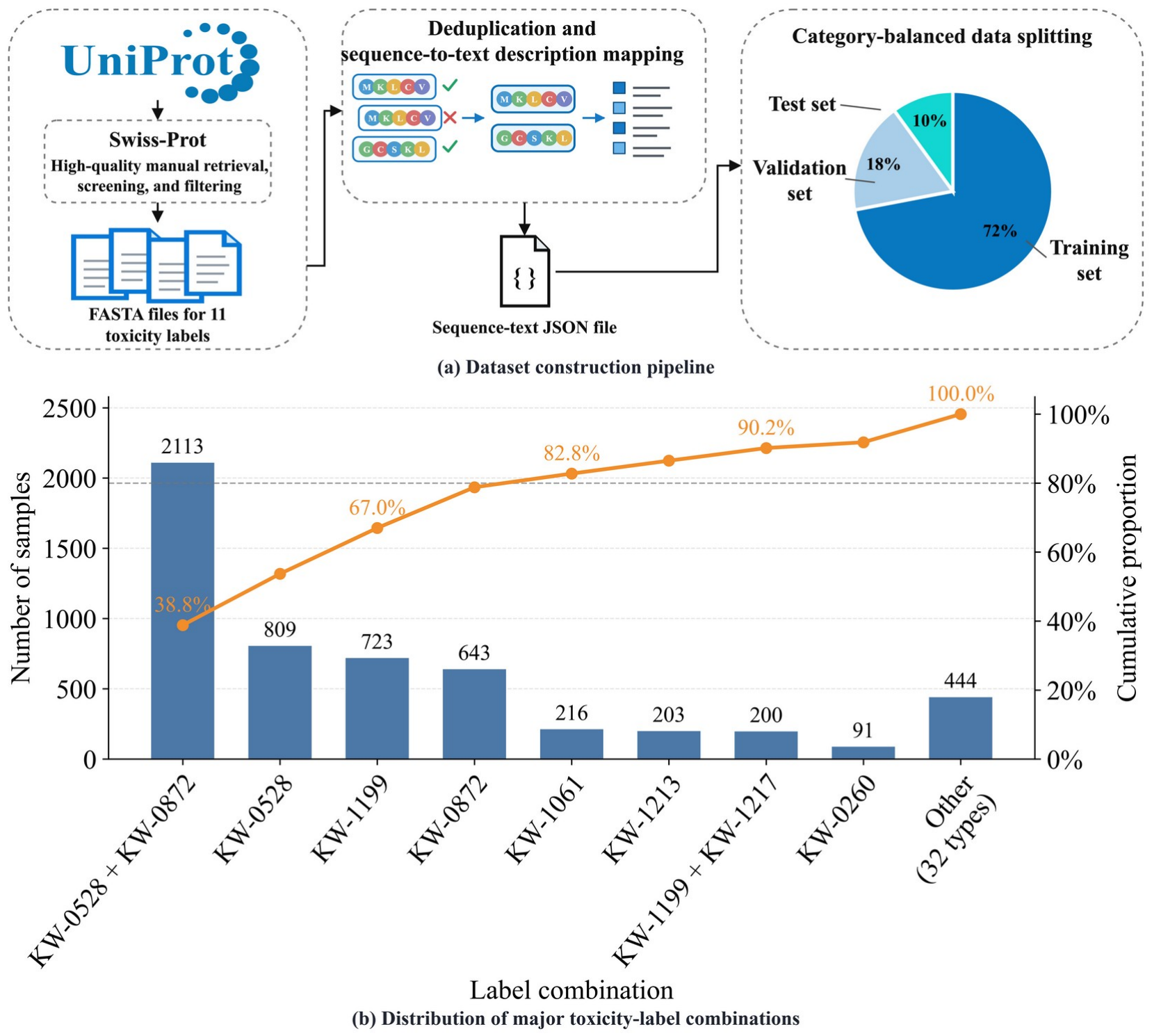
Dataset construction and label-combination distribution. (a) Construction pipeline from UniProt/Swiss-Prot retrieval to category-balanced splitting. (b) Distribution of the major toxicity-label combinations in the constructed dataset. Bars indicate the number of samples associated with each label combination, and the orange line denotes the cumulative sample proportion. The remaining 32 combinations are grouped as “Other”. Alt text: Two-panel diagram showing (a) the dataset curation and stratified splitting workflow from UniProt/Swiss-Prot to 5,442 proteins, and (b) a bar-and-line chart illustrating the long-tailed frequency and cumulative proportion of major toxicity-label combinations.

Iterative stratification (Sechidis *et al*. 2011) was used to split the 5,442 proteins into 3,946 training, 988 validation, and 508 test sequences, corresponding to approximately 72%, 18%, and 10% of the dataset, respectively. The resulting subsets contained 40, 27, and 31 distinct label combinations. Model parameters were optimized using only the training set, the validation set was used for checkpoint selection, and the test set was reserved exclusively for final evaluation.

### 2.2 LRTox framework

As shown in Fig. 2, LRTox employs a pretrained PLM ESM2 (Lin *et al*. 2023) encoder adapted via Low-Rank Adaptation (LoRA) (Hu *et al*. 2022) with rank-stabilized scaling (Kalajdzievski 2023), generating contextual embeddings that capture long-range residue interactions. Then a Label-Query Decoder assigns a learnable query vector to each toxicity label, enabling the model to capture inter-label relationships rather than treating labels as independent. During training, a Representation-Space Mixup regularization strategy is incorporated prior to decoding alongside a composite objective function integrating binary cross-entropy (BCE) and a soft Jaccard term to regularize learning under the long-tailed label distribution.

**Fig. 2.**
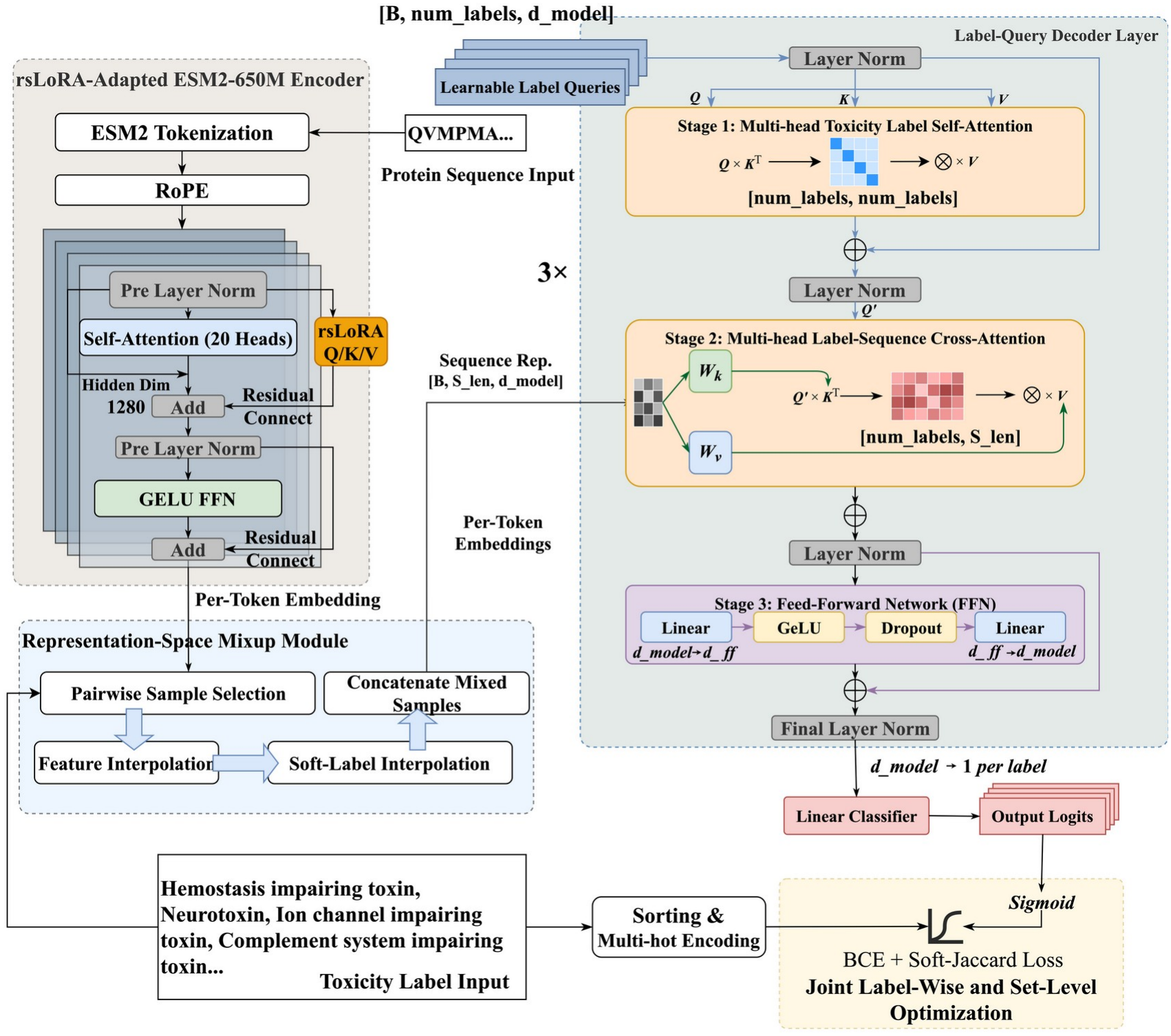
The overall framework of LRTox. It consists of an rsLoRA-adapted ESM2 encoder, a Representation-Space Mixup module, a Label-Query Decoder, and a shared classifier trained with a composite BCE and soft Jaccard loss. Alt text: Architecture diagram of LRTox showing a protein sequence encoded by an rsLoRA-adapted ESM2 model, interpolated via Representation-Space Mixup during training, decoded by three Label-Query Decoder layers with self- and cross-attention, and scored with a composite loss.

### 2.3 Protein sequence representation

We employ ESM2 (Lin *et al*. 2023), a pre-trained PLM that learns contextual representations of protein sequences from large-scale unlabeled data. Each sequence is truncated or padded to a fixed maximum length of 1,024 residues before encoding, producing uniformly sized inputs. Given the limited scale of available training data, fully fine-tuning the PLM encoder would incur substantial computational cost and increase the risk of overfitting. We therefore adopt the rank-stabilized variant of Low-Rank Adaptation (rsLoRA) for parameter-efficient fine-tuning, applying it to the query, key, and value projections. The resulting sequence representations serve as input to the Label-Query Decoder.

### 2.4 Label-query decoding

Transformer-based multi-label classifiers model dependencies among output categories (Lanchantin *et al*. 2021). Query2Label exemplifies this design, aggregating label-specific features through learnable queries and cross-attention (Liu *et al*. 2021). LRTox adapts it to protein representations: each toxicity label is assigned a learnable query, refined by label self-attention for inter-label dependencies and by label-to-sequence cross-attention for label-specific sequence evidence.

After obtaining the encoder representation 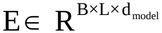 , LRTox assigns each of the K=11 toxicity labels a learnable query 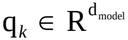 . The initial query matrix is

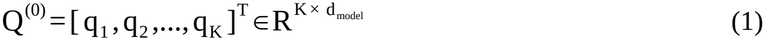

The query matrix is processed by *N*_*dec*_ decoder layers, each containing label self-attention, label-to-sequence cross-attention, and a feed-forward network with Pre-LN residual connections (Vaswani *et al*. 2017). For the *h-th* attention head in layer n, the label queries are first normalized as:

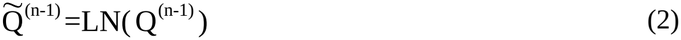

Label self-attention is then calculated as:

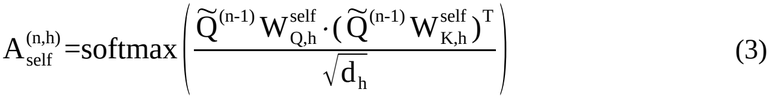

where 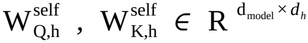 are the learnable query and key projection matrices of attention head *h*, and *d*_*h*_ *= d*_*model*_ */H* is the per-head dimension. This operation allows information exchange among toxicity-label queries. The updated queries are then normalized as:

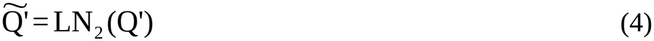

The normalized queries retrieve label-specific sequence evidence through cross-attention:

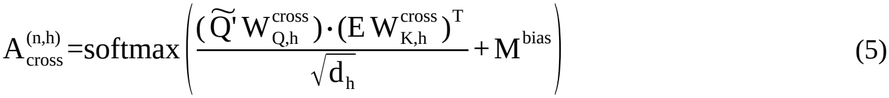

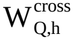 and 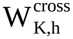 are the corresponding learnable projections for cross-attention. Q′ denotes the query representation after the self-attention residual connection, 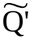 is the normalized query used in cross-attention (Eq. 4), and *M*^*bias*^ assigns −∞ to padded sequence positions. The cross-attention output is added to its residual connection and then passed through the Pre-LN feed-forward sub-module. Following the final decoder layer, an additional final layer normalization is applied before the shared linear classification head:

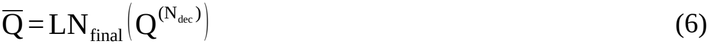

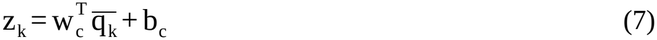

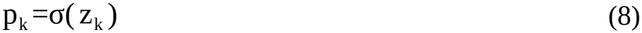

Here, *k = 1*,…,*K, and* 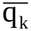 is the *k-th* normalized query representation. The shared classifier maintains parameter efficiency at the output layer, while label-specific information is encoded in the normalized final query representations.

### 2.5 Representation-space mixup

Protein sequences are composed of discrete amino acid tokens, making direct continuous interpolation in the input space unsuitable. We therefore construct mixed samples using the continuous encoder representations (Verma *et al*. 2019, Zhang *et al*. 2018). For a pair of training samples with representations (*h*_*i*_, *h*_*j*_) and multi-label targets (*y*_*i*_, *y*_*j*_), Representation-Space Mixup is defined as:

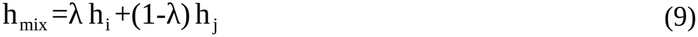

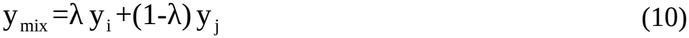

Here λ∼Beta(α,α). The same coefficient is applied to both the representation and target so that each virtual representation is paired with a consistent soft multi-label target. Within each batch, pairs with different label combinations are preferentially selected, and the valid-token masks of the paired sequences are combined so that padded positions remain excluded. To avoid imposing strong soft-label regularization before the classifier has learned from the original samples, the mixed-sample loss is incorporated progressively according to the warmup schedule defined in Eq. (15).

### 2.6 Training objective and optimization settings

For a mini-batch of *B* samples and *K* toxicity labels, let *p*_*b,k*_ and *y*_*b,k*_ denote the predicted probability and binary target for label *k* of sample *b*, respectively. Label-wise discrimination is optimized using weighted binary cross-entropy:

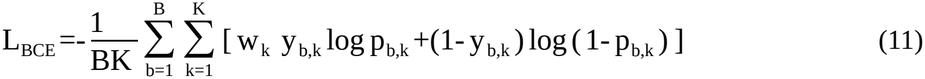

where *w*_*k*_ is the positive-class weight for label *k*. To complement the independent label-wise objective with a sample-level label-set constraint, we use the differentiable soft Jaccard loss (Rahman and Wang 2016):

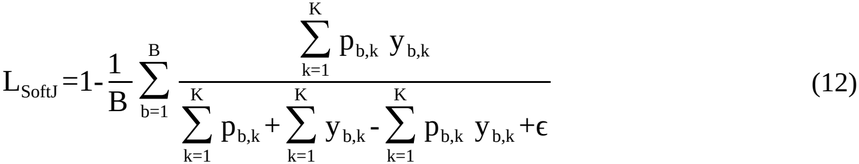

The loss for original or mixed samples is:

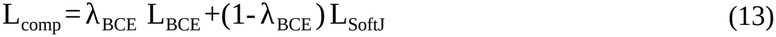

During Mixup training, the total objective combines the loss on original samples with the progressively weighted loss on mixed samples:

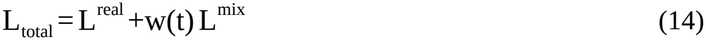

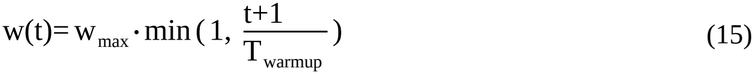

Here t ≥ 0 denotes the zero-based epoch index, wmax = 0.3, and Twarmup = 15. Thus, BCE supplies the primary label-wise supervision, while the soft Jaccard term and mixed samples provide complementary label-set and interpolation-based regularization.

LRTox used ESM2-650M as the sequence encoder and a three-layer Label-Query Decoder (eight attention heads, feed-forward dimension 2,560). rsLoRA (rank 4, scaling factor 8, dropout 0.1) was applied to the query, key, and value projections. Training ran for 50 epochs with AdamW (batch size 10); the decoder and encoder-adapter learning rates were 1×10^-4^ and 5×10^-6^, respectively. BCE and the soft Jaccard term were combined at 0.8:0.2, with positive-class weighting but without weighted sampling. Mixup used a mixing ratio of 0.2, Beta-distributed mixing coefficients (α = 0.2), a maximum mixed-sample loss weight of 0.3, and a 15-epoch warmup. Early stopping was not applied, and all results used a fixed decision threshold of 0.5.

### 2.7 Evaluation protocol and external-model alignment

Performance was evaluated using Hamming Accuracy (HA), Jaccard Score (JS), Subset Accuracy (SA), Macro-F1, Micro-F1, and per-label F1 (Wu and Zhou 2017). Let *N* be the number of test proteins, *K* the number of labels, and Y_i_ and 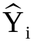 the ground-truth and predicted label sets for sample *i*. The set-based metrics are:

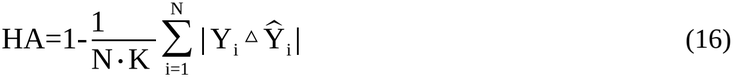

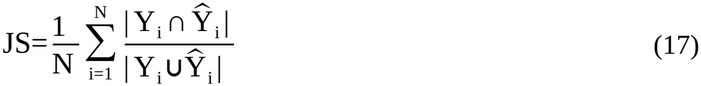

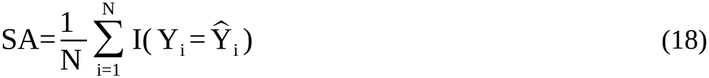

Macro-F1 gives equal weight to every toxicity label and is therefore more sensitive to rare labels, whereas micro-F1 aggregates true positives, false positives, and false negatives over all labels and is influenced more strongly by frequent labels:

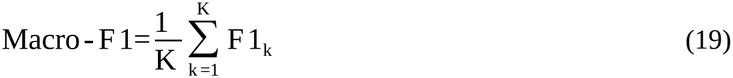

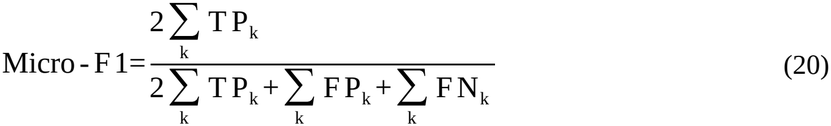

SA is the strictest metric, as a sample counts as correct only when all 11 predicted labels match the ground truth. Per-label F1 scores were additionally reported to examine performance across frequent and rare toxicity types, and all predictions were binarized at a fixed probability threshold of 0.5.

We compared LRTox with three state-of-the-art toxicity predictors. MultiToxPred predicts 27 toxin categories from engineered sequence features using ensemble learning (Beltrán *et al*. 2024); NNTox predicts 11 toxicity modes from Gene Ontology information (Jain and Kihara 2019); and MultiTox predicts four coarse mode-of-action categories (neurotoxins, cytotoxins, hemotoxins, and enterotoxins) (Sharma *et al*. 2025). All baselines were run with their original implementations.

Because the output spaces of MultiToxPred and MultiTox do not coincide with the 11-label space of this benchmark, their predictions were mapped to the common label space using a deterministic mapping fixed before evaluation (Supplementary Table S1). Labels marked “Not covered” were encoded as zeros, and a non-toxin prediction was encoded as an all-zero vector.

### 2.8 Inter-label relation interpretability analysis

#### 2.8.1 Co-annotation statistics

To characterize co-annotation patterns in the ground-truth labels, we used the *phi* coefficient to quantify the association between each pair of labels:

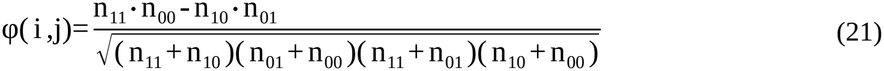

Here, *n*_*11*_ and *n*_*00*_ denote the number of samples in which both labels are present and absent, respectively; *n*_*10*_ and *n*_*01*_ denote those in which exactly one label is present (label *i* only and label *j* only, respectively). A positive value of φ (i , j) indicates co-occurrence enrichment relative to independence, whereas a negative value indicates depletion.

Because several rare toxicity labels contain very few positive samples, separate one-sided Fisher’s exact tests were performed for each label pair to evaluate co-occurrence enrichment and co-occurrence depletion. The resulting p-values were corrected using the Benjamini–Hochberg false discovery rate procedure (Benjamini and Hochberg 1995, Fisher 1922). A label pair was classified as showing statistically supported co-occurrence enrichment when *q*_*pos*_ *<* 0.05 and *lift >* 1, and as showing depletion when *q*_*neg*_ *<* 0.05 and *lift <* 1. Other label pairs were treated as statistically neutral.

#### 2.8.2 Model-output coupling and label-query attention

To characterize the coupling between model output probabilities, we define the directed conditional probability gain from label i to label j as:

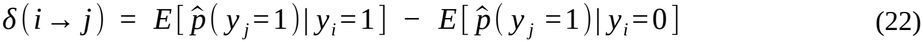

where *y*_*i*_ denotes the ground-truth value of label *i*, 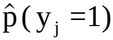 the model-predicted probability of label *j*, and E the average over the test samples in the indicated group. A positive value of δ(i → j) means that the model predicts a higher expected probability for label *j* in the presence of label *i*, i.e., a positive coupling tendency; the reverse holds for a negative value.

Because this gain is generally asymmetric, the two directions are averaged to obtain the symmetric model coupling:

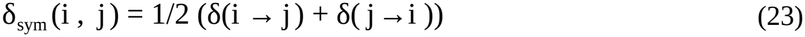

To assess its stability, 200 bootstrap resamples (Efron and Tibshirani 1993) were drawn from the test set with replacement, and a 95% confidence interval was constructed from the 2.5th and 97.5th percentiles of the resulting distribution. A label pair was regarded as exhibiting a stable nonzero coupling only when its confidence interval excludes zero.

Within the Label-Query Decoder, self-attention provides an explicit mechanism for information exchange among the learnable label queries. A relatively large entry ***A***[*i,j*] indicates that query *i* draws more information from the query *j* during decoding. The last-layer self-attention matrices were averaged across attention heads and all test samples, symmetrized, and centered by subtracting the expected value under a uniform distribution, *1/K*, yielding the excess-attention matrix:

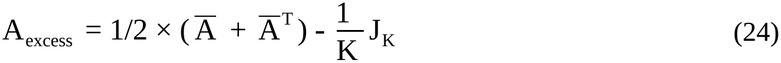

where 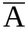 denotes the attention matrix averaged over attention heads and test samples, *J*_*K*_ denotes the *K*×*K* all-ones matrix, and *K* is the number of toxicity labels. A positive ***A***_***excess***_[*i,j*] indicates that the information exchange between the two label queries exceeds the uniform-attention baseline. This quantity does not measure the statistical correlation between the corresponding ground-truth labels; rather, it reflects how the decoder exploits interactions among label queries.

#### 2.8.3 Consensus integration

To better characterize the relationships among toxicity labels, we constructed an interpretable network in which four continuous measures, including log-transformed lift, the *phi* coefficient, symmetric model-output coupling, and symmetric excess attention, were standardized and combined with a signed Fisher-test signal into a consensus score for each label pair. The score was used to rank label pairs and to retain candidates with an absolute consensus score of at least 0.8. Pairs with an absolute consensus score of at least 0.8 or statistically supported co-occurrence coupled with concordant model-output coupling were retained as positive or negative associations (with pairs additionally showing positive excess attention representing the strongest multi-view agreement), whereas remaining pairs were treated as neutral and excluded from the top-20 visualization. Solid red and dashed blue edges denote positive and negative consensus relationships, respectively, with edge width proportional to the absolute consensus score.

## 3 Results

### 3.1 Dataset characteristics and label distribution

Table 1 summarizes the toxicity keyword definitions and the numbers of positive samples in the final cleaned dataset. Because the labels are not mutually exclusive, the sum of the label-wise counts exceeds the number of unique proteins. As shown in Fig. 1(b), the label distribution exhibits a pronounced long tail: KW-0528 and KW-0872 are the most frequent labels, whereas KW-1216 and KW-1255 are among the rarest. Together, these characteristics indicate substantial imbalance at both the individual-label and label-combination levels.

**Table 1.** Toxicity keywords and positive-sample counts.

| **ID** | **Keyword** | **Toxicity description** | **Positive instances** |
|---|---|---|---|
| 1 | KW-0528 | Neurotoxin | 3088 |
| 2 | KW-0872 | Ion channel impairing toxin | 2836 |
| 3 | KW-1199 | Hemostasis impairing toxin | 1011 |
| 4 | KW-1213 | G-protein coupled receptor impairing toxin | 276 |
| 5 | KW-1217 | Cell adhesion impairing toxin | 227 |
| 6 | KW-1061 | Dermonecrotic toxin | 218 |
| 7 | KW-0959 | Myotoxin | 159 |
| 8 | KW-0123 | Cardiotoxin | 136 |
| 9 | KW-0260 | Enterotoxin | 95 |
| 10 | KW-1216 | Complement system impairing toxin | 36 |
| 11 | KW-1255 | Viral exotoxin | 6 |

### 3.2 Performance comparison with existing methods

We compared LRTox with MultiToxPred, NNTox, and MultiTox under the external-model evaluation and label-space alignment protocol described in Materials and Methods. Because LRTox was trained directly on the present 11-label benchmark, whereas MultiToxPred and MultiTox require category alignment and do not cover the complete label space, Table 2 serves as a reference assessment rather than a strict same-task ranking.

**Table 2.** Performance comparison of LRTox with existing toxicity predictors.

| **Method** | **HA** | **JS** | **SA** | **Macro-F1** | **Micro-F1** |
|---|---|---|---|---|---|
| LRTox | **0.979** | **0.888** | **0.811** | **0.910** | **0.922** |
| MultiToxPred | 0.918 | 0.487 | 0.276 | 0.577 | 0.610 |
| NNTox | 0.787 | 0.099 | 0.012 | 0.088 | 0.171 |
| MultiTox | 0.902 | 0.467 | 0.250 | 0.143 | 0.561 |

LRTox achieved the best score on all five metrics (HA 0.979, JS 0.888, SA 0.811, macro-F1 0.910, micro-F1 0.922), exceeding the strongest baseline, MultiToxPred, by 0.333 macro-F1 and 0.535 subset accuracy. MultiTox retained high Hamming accuracy (0.902) but much lower macro-F1 (0.143) and subset accuracy (0.250), consistent with its four coarse categories being mapped onto the 11-label space. NNTox obtained macro-F1 of 0.088 and subset accuracy of 0.012, reflecting its reliance on Gene Ontology information rather than end-to-end sequence modeling. At the per-label level (Fig. 3), LRTox achieved the highest or tied-highest F1 on 10 of the 11 toxicity labels, whereas MultiToxPred was competitive only on a subset of categories directly covered by its native taxonomy.

**Fig. 3.**
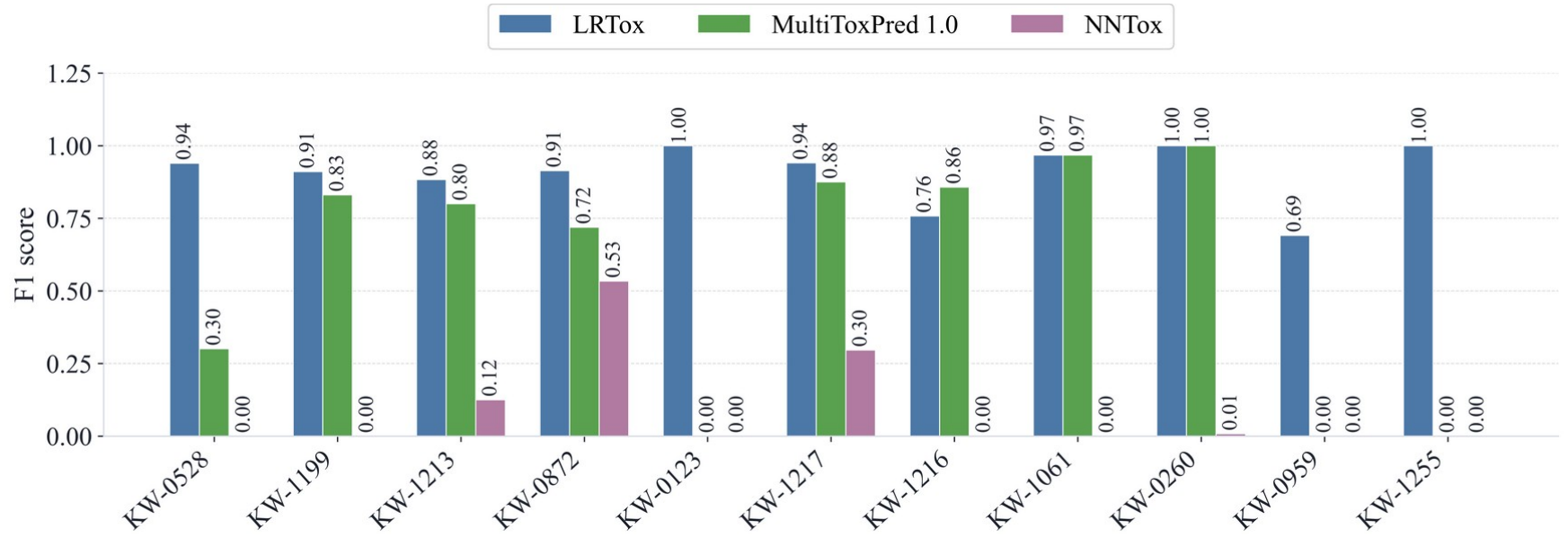
Per-label F1 scores of LRTox, MultiToxPred, and NNTox across the 11 toxicity labels. Alt text: Grouped bar chart comparing per-label F1 scores of LRTox, MultiToxPred 1.0, and NNTox across 11 toxicity labels, where LRTox achieves the highest F1 on eight labels and ties for the highest on two.

### 3.3 Contributions of model and training components

We designed four ablated variants and one non-pretrained baseline to evaluate the core components of LRTox: Mixup was disabled (w/o Mixup), the soft Jaccard term was removed (w/o soft Jaccard), the Label-Query Decoder was replaced by global mean pooling and a linear classifier (w/o Label-Query Decoder), and the ESM2 encoder was frozen (w/o rsLoRA). A one-hot CNN served as the non-pretrained sequence baseline. Table 3 summarizes the test-set performance (mean ± standard deviation over three independent runs) of LRTox alongside its component ablations and the CNN baseline.

**Table 3.** Overall performance of LRTox and its ablated variant components.

| **Models** | **HA** | **JS** | **SA** | **Macro-F1** | **Micro-F1** |
|---|---|---|---|---|---|
| LRTox | **0.979 ± 0.001** | **0.888 ± 0.005** | **0.811 ± 0.006** | **0.910 ± 0.007** | **0.922 ± 0.002** |
| w/o Mixup | 0.977 ± 0.001 | 0.879 ± 0.009 | 0.795 ± 0.015 | 0.887 ± 0.017 | 0.917 ± 0.005 |
| w/o soft Jaccard loss | 0.976 ± 0.002 | 0.875 ± 0.010 | 0.793 ± 0.016 | 0.909 ± 0.004 | 0.915 ± 0.008 |
| w/o Label-Query Decoder | 0.971 ± 0.000 | 0.856 ± 0.003 | 0.757 ± 0.004 | 0.839 ± 0.020 | 0.897 ± 0.002 |
| w/o rsLoRA | 0.978 ± 0.002 | 0.887 ± 0.009 | 0.809 ± 0.014 | 0.891 ± 0.012 | 0.920 ± 0.007 |
| Baseline CNN+one-hot | 0.920 ± 0.003 | 0.671 ± 0.009 | 0.457 ± 0.009 | 0.533 ± 0.015 | 0.754 ± 0.008 |

Removing the Label-Query Decoder caused the largest drop (SA − 0.054, macro-F1 − 0.071), indicating that explicit label-dependency modeling is the main source of the architectural gain. Mixup and the soft Jaccard term contributed complementary gains: disabling Mixup lowered both SA and macro-F1, whereas removing the soft Jaccard term mainly reduced set-level agreement (JS and SA) with little change in macro-F1.

In a representative single-seed comparison (Fig. 4(a)), the Mixup gains concentrated on low-frequency labels: F1 increased by 0.095 for KW-1216, by 0.027 for KW-1217, and by 0.022 for KW-1213, whereas the three most frequent labels (KW-0528, KW-0872, and KW-1199) changed by less than 0.006. Four labels were unchanged, and the two decreases occurred on labels that already reached F1 ≥ 0.93 without Mixup. Fig. 4(b) shows higher per-label F1 for the complete model across most labels than for the CNN baseline and the variant without the Label-Query Decoder. The other component removals produce smaller, label-dependent changes, consistent with Table 3.

**Fig. 4.**
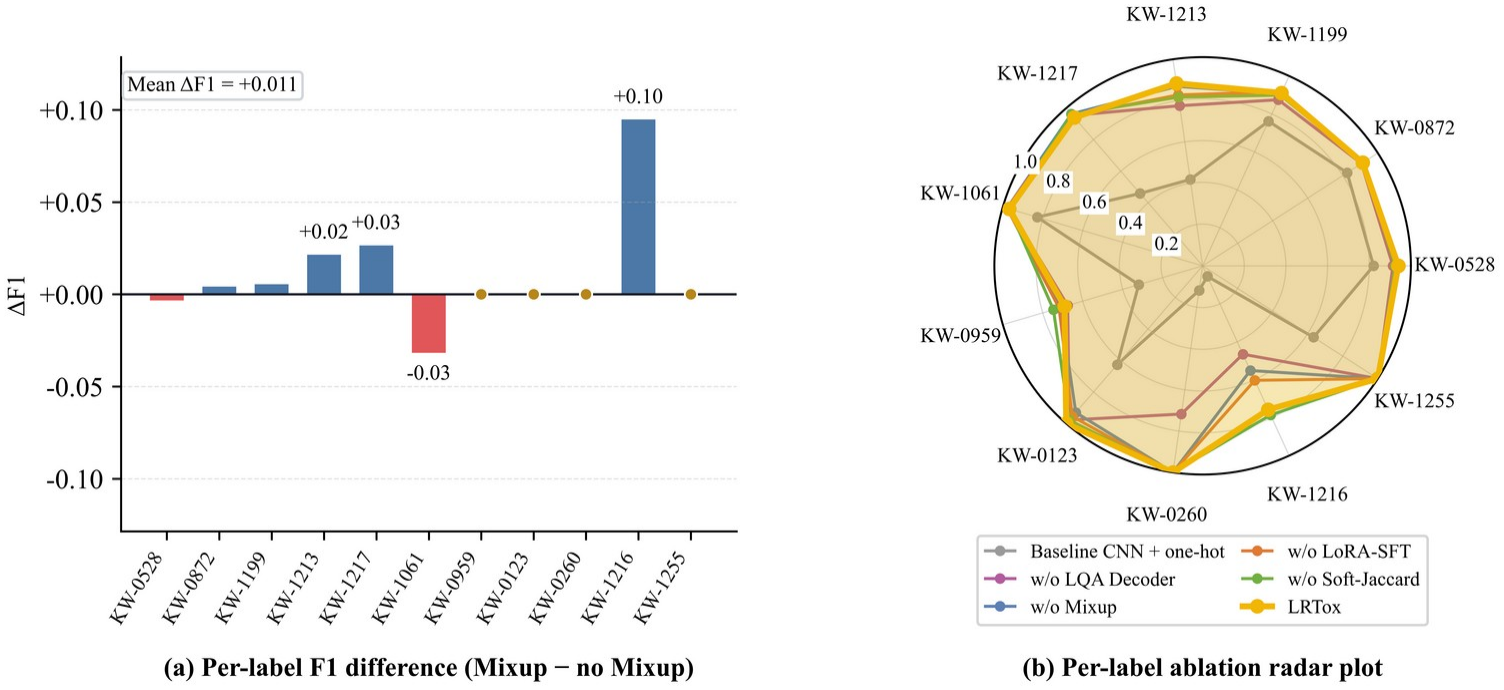
Per-label ablation analysis of LRTox. (a) F1 difference between Representation-Space Mixup and the variant without Mixup in a representative run; orange markers on the zero line indicate labels whose F1 was unchanged. (b) Radar chart comparing three-run mean F1 of the complete model and the ablated variants (w/o LQA Decoder and w/o LoRA-SFT denote w/o Label-Query Decoder and w/o rsLoRA in Table 3, respectively). Alt text: Two-panel chart showing (a) a bar plot of per-label F1 differences with and without Mixup, highlighting gains on low-frequency labels, and (b) a radar plot comparing per-label F1 profiles across LRTox, four ablated variants, and the CNN baseline.

### 3.4 Concordance between model-learned label associations and annotation statistics

We then examined toxicity-label relationships from three evidence sources, namely model-output coupling, label-query attention, and ground-truth co-occurrence, and integrated them into a consensus network (Fig. 5).

**Fig. 5.**
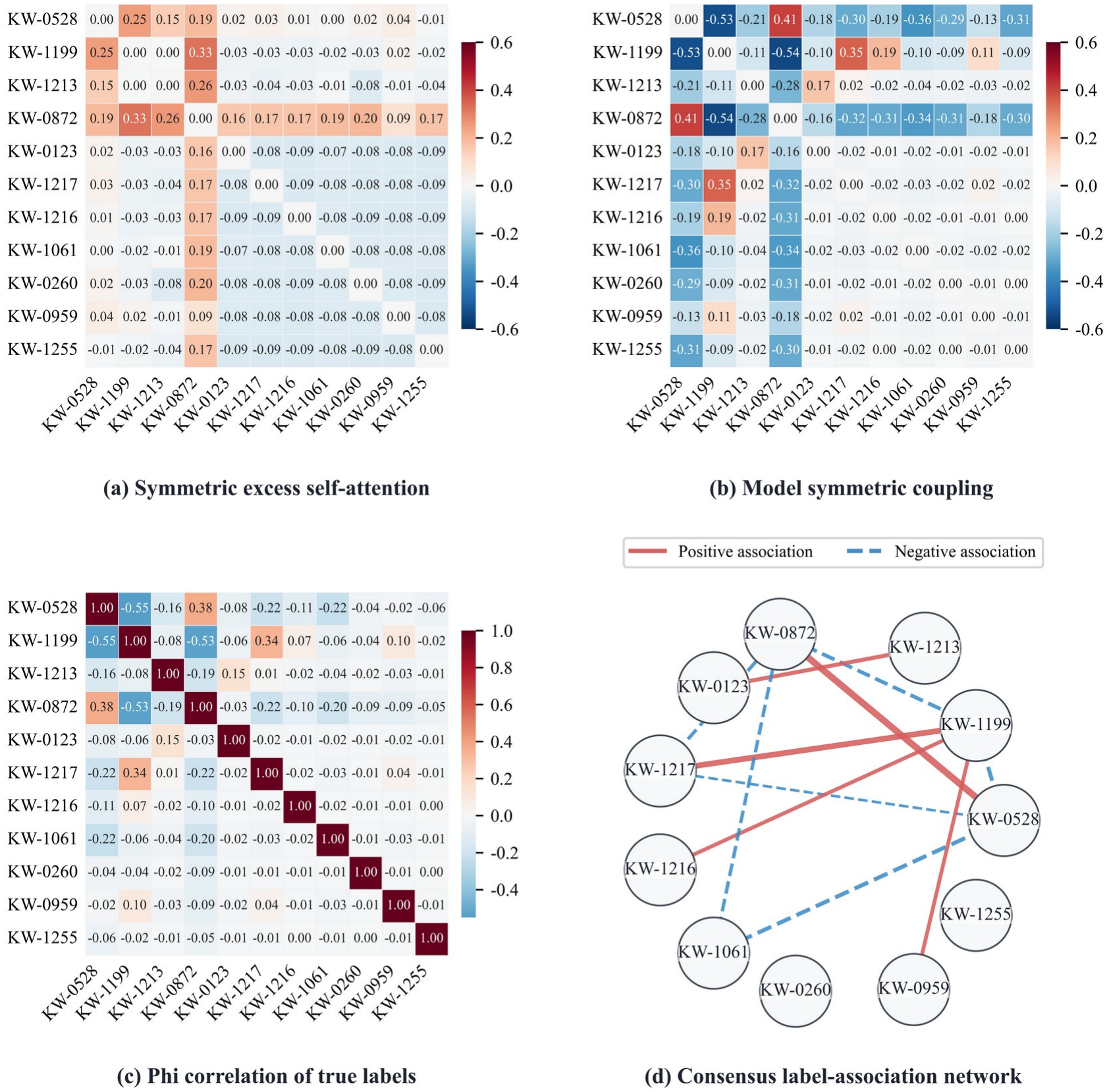
Complementary evidence for toxicity-label relationships. (a) Symmetric excess self-attention from the final Label-Query Decoder layer. (b) Symmetric coupling derived from model output probabilities. (c) Phi correlations calculated from the ground-truth labels. (d) Consensus label-relation network integrating annotation-level, output-based, and attention-based evidence. Alt text: Four-panel figure displaying three 11-by-11 heatmaps of excess self-attention, model-output coupling, and ground-truth phi correlations, alongside a consensus network graph separating neurotoxicity-related labels from hemostasis- and cell-adhesion-related labels.

The *phi* coefficient matrix of the ground-truth labels (Fig. 5(c)) showed localized positive associations alongside broadly distributed negative ones, indicating that several toxicity labels were co-annotated less often than expected; such patterns may reflect biological specialization, dataset composition, or annotation practice. Representative label pairs showed the same association direction in these statistics and in the symmetric model coupling matrix (Fig. 5(b)), providing partial data-level support for the model-side patterns. The symmetric excess attention map (Fig. 5(a)) agreed with the coupling map in several high-magnitude regions, suggesting that label-query interactions were partially reflected in the output probabilities. Attention magnitude, however, does not encode association direction (Jain and Wallace 2019): a pair with negative coupling may still receive above-baseline attention, because self-attention can represent both reinforcing and contrasting dependencies, as KW-0872 and KW-1199 illustrate.

Integrating the three measures into the consensus network (Fig. 5(d)) separated neurotoxicity-related annotations from those related to hemostasis and cell adhesion. The network, however, summarizes cross-source statistical agreement and does not by itself establish biological antagonism or causality. Representative label-pair statistics are reported in Table 4.

**Table 4.**
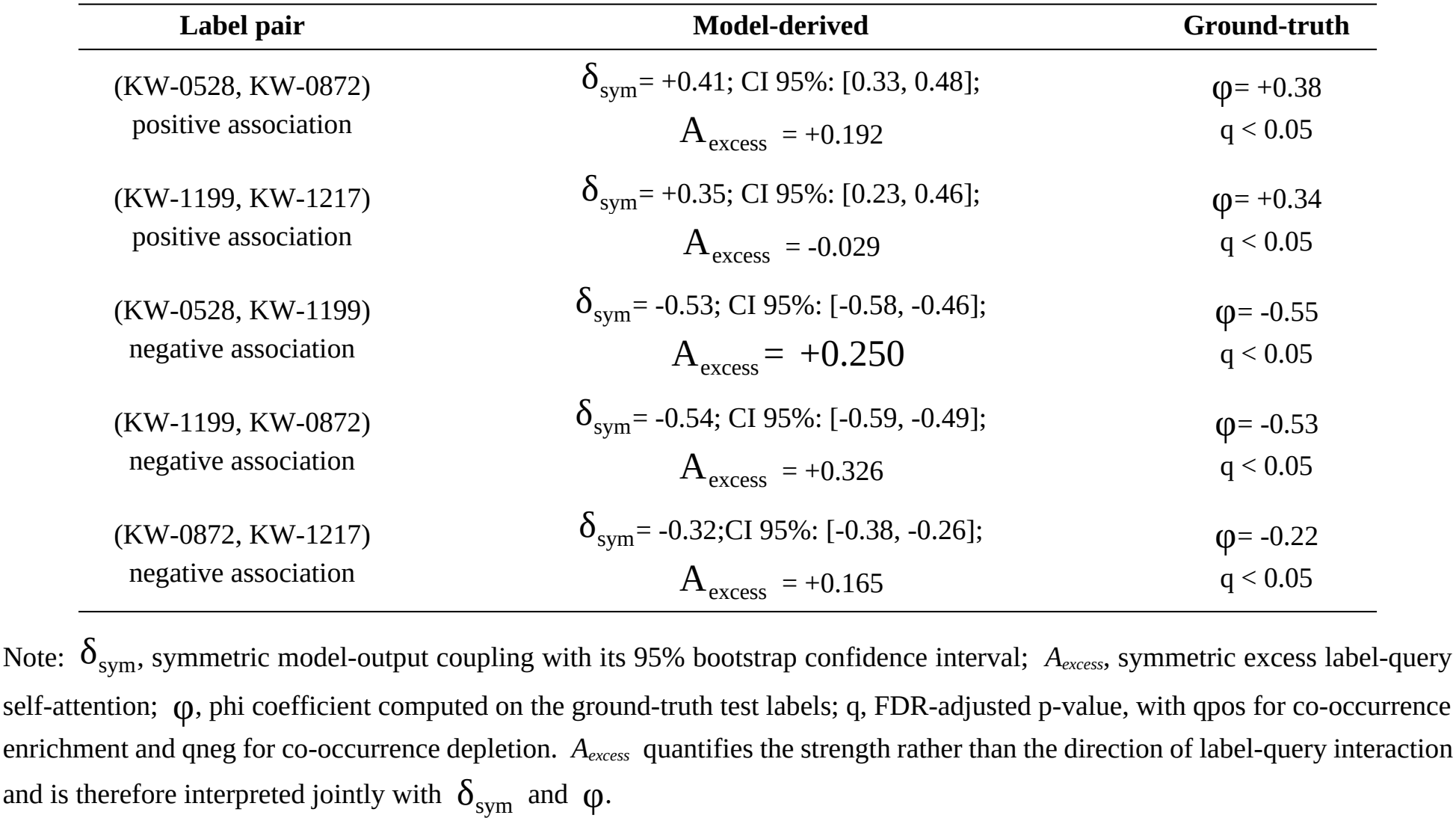
Representative positive and negative associations between toxicity labels.

| **Label pair** | **Model-derived** | **Ground-truth** |
|---|---|---|
| (KW-0528, KW-0872)<br>positive association | δ<sub>sym</sub>= +0.41; CI 95%: [0.33, 0.48];<br>A<sub>excess</sub> = +0.192 | φ= +0.38<br>q < 0.05 |
| (KW-1199, KW-1217)<br>positive association | δ<sub>sym</sub>= +0.35; CI 95%: [0.23, 0.46];<br>A<sub>excess</sub> = -0.029 | φ= +0.34<br>q < 0.05 |
| (KW-0528, KW-1199)<br>negative association | δ<sub>sym</sub>= -0.53; CI 95%: [-0.58, -0.46];<br>A<sub>excess</sub>= +0.250 | φ= -0.55<br>q < 0.05 |
| (KW-1199, KW-0872)<br>negative association | δ<sub>sym</sub>= -0.54; CI 95%: [-0.59, -0.49];<br>A<sub>excess</sub> = +0.326 | φ= -0.53<br>q < 0.05 |
| (KW-0872, KW-1217)<br>negative association | δ<sub>sym</sub>= -0.32;CI 95%: [-0.38, -0.26];<br>A<sub>excess</sub> = +0.165 | φ= -0.22<br>q < 0.05 |

Note: δ<sub>sym</sub>, symmetric model-output coupling with its 95% bootstrap confidence interval; *A<sub>excess</sub>*, symmetric excess label-query self-attention; φ, phi coefficient computed on the ground-truth test labels; q, FDR-adjusted p-value, with qpos for co-occurrence enrichment and qneg for co-occurrence depletion. *A<sub>excess</sub>* quantifies the strength rather than the direction of label-query interaction and is therefore interpreted jointly with δ<sub>sym</sub> and φ.

## 4 Discussion

LRTox predicts multiple toxicity labels jointly from protein sequences, with the Label-Query Decoder contributing the largest gain among the ablated components. Such predictions may help prioritize proteins for functional characterization. More broadly, this end-to-end, sequence-based multi-label formulation removes the need for auxiliary biological annotations such as Gene Ontology terms.

Several of the associations learned by LRTox align with toxin functions documented independently in the literature. The neurotoxin vs. ion channel impairing toxin pair (KW-0528, KW-0872) and the hemostasis impairing toxin vs. cell adhesion impairing toxin pair (KW-1199, KW-1217) show concordant positive associations in both model-output coupling and ground-truth phi coefficients (Table 4). Both pairings correspond to well-documented multi-functional toxin mechanisms: the neurotoxin–ion channel pairing is exemplified by α-bungarotoxin, which blocks nicotinic acetylcholine receptors (Rahman *et al*. 2020), and the hemostasis–cell adhesion pairing matches the action of disintegrins, which interfere with integrin-mediated platelet aggregation and cell adhesion (Almeida *et al*. 2023, Kolvekar *et al*. 2023). Conversely, negatively associated pairs such as (KW-0528, KW-1199) show concordant negative associations consistent with the functional differentiation reported among venom toxin families (Casewell *et al*. 2013), although neurotoxins also occur in hemotoxic venoms (Osipov and Utkin 2023). Modular expression of neurotoxic and hemorrhagic toxins in palm pit vipers offers a further example of such functional differentiation (Mason *et al*. 2020). Taken together, these findings indicate that LRTox not only predicts multiple toxicity labels but also reveals biologically meaningful relationships among the toxicity labels.

While LRTox improves multi-label toxicity prediction, several limitations remain. First, as a sequence-based model, LRTox could be improved by incorporating protein structural information. Second, although Representation-Space Mixup substantially improves prediction for low-frequency labels, it cannot compensate for the absolute scarcity of annotations for extremely rare labels such as KW-1255, for which only six instances are annotated; this limitation underscores the need for broader curation of benchmark datasets by the community. Finally, prospective experimental validation would help determine how these predicted associations manifest in specific venom cocktails and complex physiological settings, and would clarify the model’s generalizability and its potential utility in biosafety assessment and drug discovery.

In summary, we proposed LRTox, which couples rsLoRA-adapted PLM encoding with label-query decoding to address label dependencies and long-tailed label distributions in multi-label protein toxicity prediction, and outperformed published predictors under a unified fine-grained label space. Ablations identified the Label-Query Decoder as the largest contributor, with complementary gains from Representation-Space Mixup and the soft Jaccard term. Model-learned label associations agree with annotation statistics, offering an interpretable view of toxicity-label dependencies and testable hypotheses for downstream toxicological studies.

## Author contributions

**Zihao Wang**: Writing–original draft, Visualization, Validation, Software, Methodology,

Formal analysis, Conceptualization. **Haohan Zhang**: Data curation, Investigation, Visualization, Methodology. **Zhihong Zhao**: Resources, Conceptualization, Funding acquisition. **Yang Yang**: Supervision, Resources, Project administration, Methodology,

Funding acquisition. **Wenying Yan**: Writing– review & editing, Supervision, Resources, Project administration, Conceptualization, Funding acquisition.

## Acknowledgements

During the preparation of this manuscript, the authors used DeepSeek for language refinement, such as grammar and phrasing. After using these tools, the authors reviewed and edited the content as needed and assume full responsibility for the content of the published article.

## Supplementary data

Supplementary Table S1 accompanies this preprint.

## Data availability

The source code and benchmark dataset splits of LRTox are publicly available at https://github.com/SZMIH/LRTox.

