## Supplementary Table S1 for "LRTox: A Label-Relation-Aware Transformer for Interpretable Multi-Label Protein Toxicity Prediction"

### Supplementary Table S1. Alignment of external-model outputs to the 11 UniProt toxicity labels used in this study.

To enable evaluation under a common output format, the predictions of MultiToxPred 1.0, NNTox, and MultiTox were mapped to the 11 UniProt toxicity keywords used in this study. Supplementary Table S1 lists the correspondence rules. Labels marked as “Not covered” were set to zero. A non-toxin prediction from any external model was encoded as an 11-dimensional all-zero vector. For MultiToxPred 1.0, records with an empty predicted class were encoded as all-zero vectors, and the output category “Target cell membrane” was mapped to KW-0528.

| Label | NNTox | MultiToxPred 1.0 | MultiTox |
| --- | --- | --- | --- |
| KW-0528 | Direct mapping | Neurotoxin-related<br>Acetylcholine-receptor-related | Neurotoxin |
| KW-1199 | Direct mapping | Coagulation-related<br>Fibrinolysis-related<br>Hemorrhage-related<br>Platelet-aggregation-related | Hemotoxin |
| KW-1213 | Direct mapping | G-protein-coupled-receptor | Not covered |
| KW-0872 | Direct mapping | Potassium-related<br>Sodium-related<br>Calcium-related<br>Other ion-channel-related | Not covered |
| KW-0123 | Direct mapping | Not covered | Not covered |
| KW-1217 | Direct mapping | Direct mapping | Cytotoxin |
| KW-1216 | Direct mapping | Direct mapping | Not covered |
| KW-1061 | Direct mapping | Direct mapping | Not covered |
| KW-0260 | Direct mapping | Direct mapping | Direct mapping |
| KW-0959 | Direct mapping | Not covered | Not covered |
| KW-1255 | Direct mapping | Not covered | Not covered |
